# The distribution and diversity of plasmid-encoded defense systems vary with plasmid taxonomy and ecology

**DOI:** 10.64898/2026.12.23.776395

**Authors:** Alyssa Jamora, Rachel Contarin, Charles Coluzzi, Anne Chevallereau

## Abstract

Plasmids drive bacterial evolution by spreading adaptive genes, such as virulence and antimicrobial resistance genes. Recent studies revealed that plasmids also frequently encode defense systems, shaping bacterial immunity. Here, we analyzed over 60,000 plasmids to investigate how the distribution and diversity of defense systems vary with plasmid lineage, mobility and host range. More than one third of all plasmids encode defense systems. Yet, their prevalence and diversity vary considerably across plasmid lineages. Defense systems are more frequent in large, mobile plasmids and are preferentially associated with plasmid of intermediate host range, in contrast to antimicrobial resistance genes, which are preferentially associated with plasmids of broad host range. Despite these differences, plasmid lineages enriched in antimicrobial resistance genes are three times as likely to be enriched in defense systems as other lineages. Our findings suggest that plasmid lineages differ in their potential to disseminate adaptive traits, and that these differences depend on the trait under selection.

## Introduction

Mobile genetic elements (MGEs), such as bacteriophages (phages) and conjugative elements, are major drivers of horizontal gene transfer in bacteria. Their interactions with bacterial hosts span a continuum from mutualism to parasitism. While MGEs can provide beneficial functions to their bacterial host, their maintenance and transfer can impose substantial fitness costs and, in the case of phages, lead to host cell death. To control the flow of MGEs, bacteria have evolved a remarkable diversity of defense systems that limit MGE entry, replication or transfer^1^. Recently, genomic and functional studies have revealed that defense systems are not only encoded on bacterial chromosomes, but often found within MGE themselves^2–12^, which drive rapid gain, loss and redistribution of defenses^2,4,8^. Yet, little is known about how defense systems are distributed across MGE lineages or whether their carriage is associated with traits that influence MGE spread, such as mobility and host range. These relationships remain incompletely resolved partly because delimiting MGEs in bacterial genomes, reconstructing their lineages and identifying their ecological traits remain difficult to achieve at scale. Plasmids provide a particularly suitable case study for investigating these questions. They have diverse lifestyles in terms of transfer autonomy and host range and recent computational advances have made it possible to characterize plasmid lineages and their lifestyles across large genomic collections^13–16^.

Plasmids are major drivers of bacterial evolution and well-established vectors of adaptive genes in bacterial communities, including those encoding virulence factors, or conferring resistance to heavy metals and antimicrobials^17^. In contrast, plasmids’ role in spreading anti-MGE defense systems has received less attention, even though anti-phage defense systems were identified on plasmids several decades ago^18–21^. Recently, few studies have begun to explore the prevalence of plasmid-encoded defense systems. Genomic analyses have shown that defense genes are enriched on plasmids, which may favor their persistence in waste water bacterial communities^22^, and that they are frequently associated with antimicrobial resistance genes^23^. In addition, functional exploration of lactococcal plasmidome uncovered novel defense systems, suggesting that plasmids may represent an untapped source of defense mechanisms^24^. Together, these studies highlight plasmids as important reservoirs of bacterial immunity genes that may promote their persistence and spread in bacterial populations. However, the ecological and evolutionary traits of plasmids that carry defense systems remain poorly understood.

Addressing this question requires a framework allowing the comparison of related plasmids, which has recently been made possible by the establishment of evolutionary cohesive groups of plasmids known as Plasmid Taxonomy Units (PTUs)^16^. For example, previous work using this framework showed that antimicrobial resistance genes are preferentially associated with broad host range and fast-evolving plasmid lineages^25^. This demonstrates that plasmid lineage and ecology can structure the distribution of adaptive cargo, but whether defense systems follow a similar pattern is unknown. Like antibiotics, phages impose strong and often unpredictable selective pressure on bacterial populations. As plasmid mobility and host range impact how plasmids spread across bacterial populations, we hypothesize that both traits influence the prevalence and diversity of defense systems encoded by plasmids. However, the selective benefits of defense systems result from multipartite interactions: between bacteria and plasmids, as well as between plasmids and other MGEs that compete for access to host resources^4^. Hence, the ecological and evolutionary traits favoring the spread of defense systems may differ from those favoring the spread of antimicrobial resistance. To test our hypothesis, we examine how the prevalence and diversity of defense systems vary across plasmid lineages, and ask if this variation is associated with specific ecological traits including host range and mobility. Finally, we explore whether defense systems and antimicrobial resistance genes are preferentially carried by the same or distinct plasmid lineages.

## Results

### Defensive plasmids are abundant and widespread

We analyzed all plasmids available in RefSeq using DefenseFinder^26^ to search for defense systems. Of the 60,674 plasmids in our dataset, 21,701 (35.8%) encoded at least one defense system (hereafter referred to as pDEF, or defensive plasmid). pDEFs were found in 20 of the 26 bacterial phyla represented in our dataset. The six remaining phyla contained fewer than five plasmids (Table S1). The 21,701 pDEF encoded 40,676 defense systems, categorized in 246 different types (out of 320 detectable by DefenseFinder) and 469 different subtypes. A few defense system types accounted for a large fraction of the detected systems, with Mok_Hok_Sok (5076), MazEF (4193), RM_Type_II (2834), RM_Type_I (2734), and CBASS (1456) being the most abundant. Nonetheless, we found a considerable diversity of associations between defense systems carried by plasmids, with 3,019 distinct defense repertoires. The most frequent association found was between Mok_Hok_Sok and MazEF (Fig. 1A).

**Figure 1:**
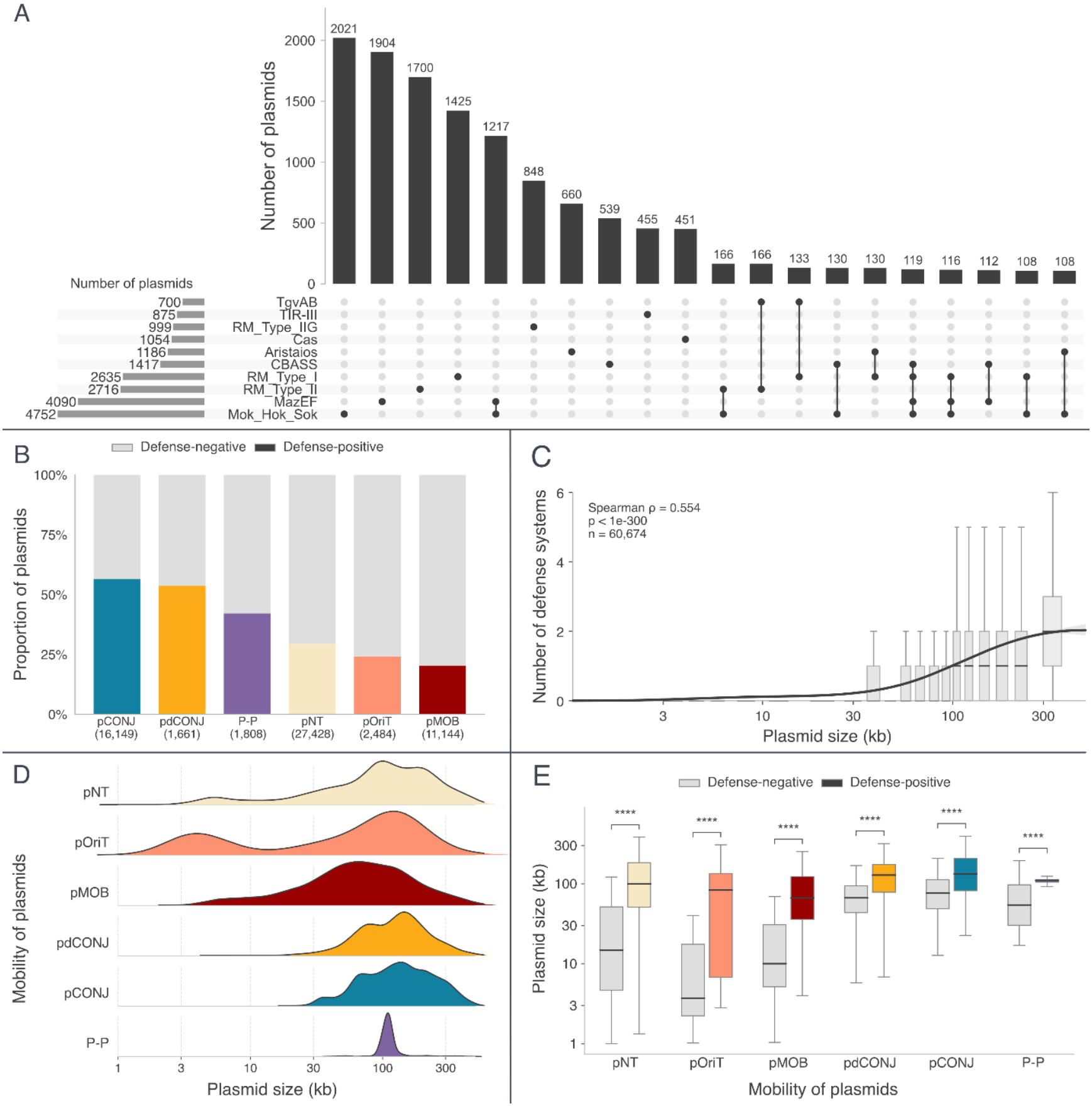
Distribution of defense systems according to plasmid mobility and size. **(A)** UpSet plot showing the 20 most frequent combinations of the most prevalent defense system types. Horizontal bars indicate the number of plasmids encoding at least one system of each type. Vertical bars indicate the number of plasmids encoding each combination of defense types. **(B)** Proportion of plasmids encoding at least one defense system (in color) or none (grey) for each mobility type. **(C)** Number of defense systems encoded by plasmids as a function of their size. The correlation was assessed using Spearman’s rank correlation coefficient (*n* = 60,674). **(D)** Kernel density estimates of the size distributions of pDEF for each mobility type. **(E)** Size distributions of pDEF (in color) and plasmids lacking defense systems (grey) for each mobility type (Mann–Whitney U test, ****FDR-adjusted P < 10⁻⁴). In **(C)** and **(E)**, boxes delimit the interquartile range (IQR), horizontal lines indicate the median and whiskers extend to 1.5 times the IQR from the quartiles. Plasmid sizes are shown on a logarithmic scale in **(C–E)**.

The proportion of pDEF varied across mobility classes, with the highest prevalence among conjugative plasmids (pCONJ, 55.4%) and the lowest among mobilizable plasmids (pMOB, 20.3%) (Fig. 1B). Most pDEF encode few defense systems, with a median of one across all mobility classes except for conjugative plasmids, which encoded a median of two (Fig. S1). The number of defense systems was correlated with plasmid size, with larger plasmids generally encoding more systems (Spearman’s ρ = 0.554, P < 10⁻³⁰⁰; Fig. 1C). The median size of pDEF was 4.3 times that of the other plasmids (111.5 kb vs. 26.0 kb, Mann–Whitney U test, P < 10⁻³⁰⁰; Fig. S2). Since pCONJ are usually larger than other plasmids and have the highest frequency of defense systems, we made the same analysis for each type of mobility. In all cases, pDEFs were significantly larger than plasmids lacking defense systems. Interestingly, the differences in median size were much more pronounced in non-autonomous plasmids (Fig. 1D-E, Mann–Whitney U tests, all FDR-adjusted P < 0.0001). Overall, these results suggest defense systems encoded on plasmids are abundant, widespread and diverse, and that they tend to be associated to conjugative and large plasmids.

### Specific plasmid lineages are enriched in defense systems

To assess if defense systems are associated with specific plasmid lineages, we identified the Plasmid Taxonomy Units (PTUs) of the 60,674 plasmids. PTUs are cohesive groups of plasmids that share high average nucleotide identity and approximately similar size. More than half (53.4%; 32,398) of the plasmids and half (55.5%; 12,044) of those containing defense systems could be assigned to one of the previously described 1562 PTUs (Table S1). About half of these PTUs (51%; 793) did not contain defense systems. In the others, plasmids carrying defense genes had widely variable frequencies (Fig. 2, Table S2). We then tested if some PTUs were enriched in pDEFs (see Methods). Of the 1,562 PTUs, 276 contained significantly more pDEFs than expected by chance. Some of these PTUs were almost exclusively composed of pDEFs, with the most extreme case being PTU-HI1B (IncHI1B/IncFIB and relatives), in which all plasmids encoded defense systems (Fig. 2). Together, these results suggest that defense systems are preferentially associated with specific plasmid lineages.

**Figure 2:**
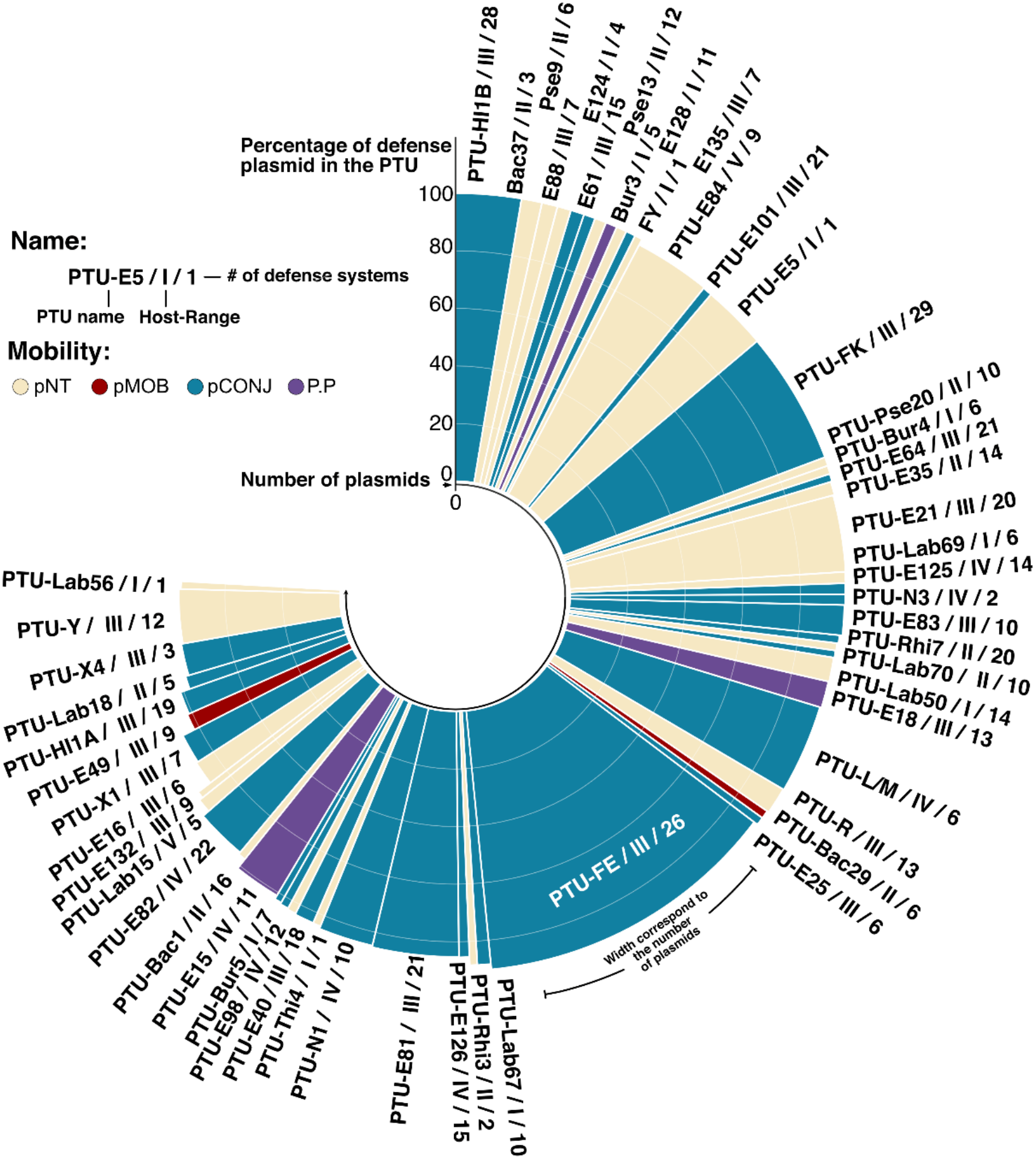
Host range, mobility, diversity, and frequency of defense systems among the 60 most prevalent PTUs enriched in defense systems. Bar width represents the number of plasmids in each PTU, while bar color indicates the predominant mobility type. Bar height represents the proportion (percentage) of plasmids carrying defense systems within each PTU. PTUs are arranged in decreasing order of this proportion. PTU names are shown above the bars. Roman numerals indicate the host range of each PTU, whereas Arabic numerals indicate the number of distinct defense-system classes carried by plasmids within the PTU. pNT, non-transmissible plasmid; P.P, Phage-Plasmid; pMOB, mobilizable plasmid; pCONJ, conjugative plasmid.

### PTUs enriched in defensive plasmids are more mobile and have intermediate host range

To study the mobility of plasmids in relation to the presence of defense systems, we identified the most frequent mobility of each PTU and assigned it to the group, as done previously^25^. We then assessed the association between the mobility of a PTU and its enrichment in defense systems using logistic regression. We found that PTUs mainly composed of autonomously transmissible plasmids (conjugative plasmids or Phage-Plasmids), were more enriched in pDEF than others (logistic regression Pvalue = 2.2.10-^14^, OR 2.96, Table S3). Because the median size of the plasmids and the total number of plasmids within a PTU can impact these results, we added them as explanatory variables of the relationship, but the association remained significative (P value 1.6.10^-7^, OR 2.21, Fig. 3A, Table S4).

**Figure 3:**
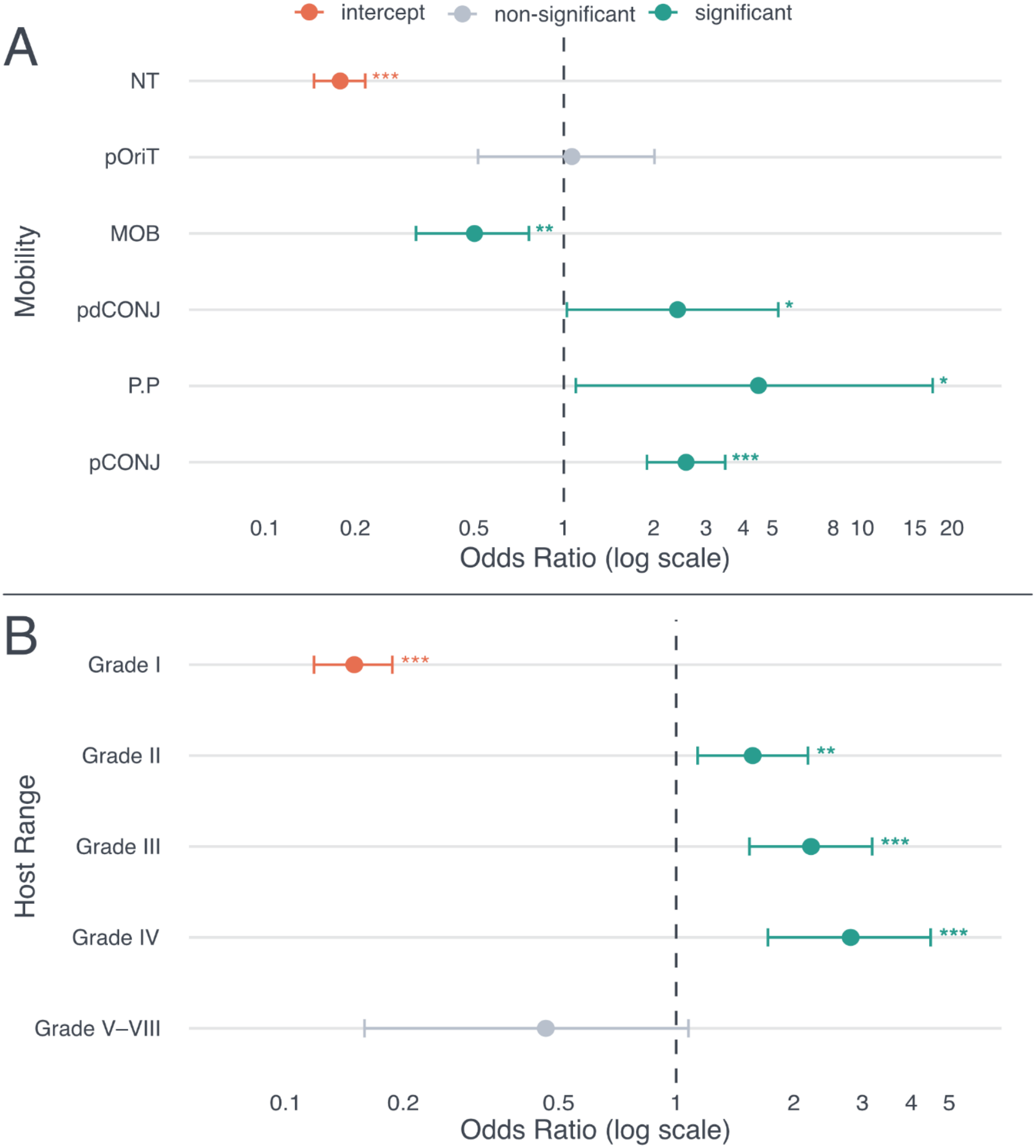
Association between defense system enrichment and plasmid mobility and host range. Forest plots showing the odds ratios (ORs) from a logistic regression models testing the association of PTU defense system enrichment with **(A)** mobility class and **(B)** host range. PTUs were classified as enriched when pDEF were overrepresented compared to the entire dataset. Point represent ORs and horizontal bars indicate the 95% confidence intervals. The vertical dashed line indicates the null expectation (OR = 1). Reference categories are NT mobility (A) and Grade I host range (B). Colors and asterisks denote the statistical significance and the significance levels of the model coefficients (*p < 0.05, ** p < 0.01, *** p < 0.001).

To test if defensive plasmids have specific host ranges, we compared the host range of PTUs enriched in pDEF with other PTUs. For these analyses, we used a previously published classification of PTU host ranges^16^. In this study, host ranges were classed in six groups from Grade I (narrowest) to Grade VI (broadest). To have enough sample size for statistical analyses, we put together the classes V and VI^25^. We then assessed the association between the host-range of a PTU and its enrichment in defense systems using logistic regression. We found that PTU enriched in defense systems were more associated with intermediate host-ranges (Grades II, III, IV, Fig. 3B, OR = 1.57, 2.21 and 2.80, *P* = 2.2 × 10⁻⁷). As the difference in plasmid number in certain PTUs and the mobility could impact the PTU host range, we added them as an explanatory variable in the statistical model. The association between PTUs enriched in defensive plasmids and the intermediate host ranges remained significant (OR = 1.42, 1.85 and 2.20, for grades II, III, IV respectively, P= 8.10^-5^, Table S5).

Altogether, these results suggest that defensive plasmids tend to be more autonomous in transfer than non-defensive plasmids, and tend to have an intermediate host range.

### Specific PTUs carry a high diversity of defense systems

To assess whether the 276 PTUs enriched in pDEF were typically associated with one or several defense system types, we examined the defense repertoire of each of them. The number of defense types per PTU ranged from 1 to 29, with a median of 4 (Fig. S3). We used studentized residuals to identify PTUs with higher or lower Shannon diversity than expected given the total number of defense systems identified in each PTU. Most PTUs (54.7%) had a diversity close to expectations (studentized residuals between −1 and 1). However, 81 PTUs (29.3%) had lower defense system diversity than expected (studentized residuals < −1) (Table S6), including 53 PTUs in which only a single defense system type was detected. The repertoires of PTUs with the lowest diversity were dominated by a few recurrent defense types, including Mok–Hok–Sok, MazEF, and Type II and Type III restriction–modification systems (Fig. 4). Conversely, 44 PTUs (15.9%) displayed higher defense diversity than expected (studentized residuals > 1) (Fig. 4). In some extreme cases, we found 21 defense types among only 17 plasmids in PTU-E202 and 13 among the eight plasmids of PTU-Rhi9. We then assessed whether defense system diversity was associated with plasmid mobility or host range. Higher defense diversity was associated with autonomous transfer (pCONJ or P-P) and intermediate host ranges (grades III and IV) (logistic regression, OR = 2.14, P=7.9.10^-6^ and OR = 1.94, P=1.4.10^-4^, respectively, Table S7). Together, these results suggest that a few recurrent defense types account for much of the enrichment in pDEF within many PTUs, whereas a smaller subset of PTUs with autonomous transfer and intermediate host ranges contain plasmids that harbor diverse defense repertoires.

**Figure 4:**
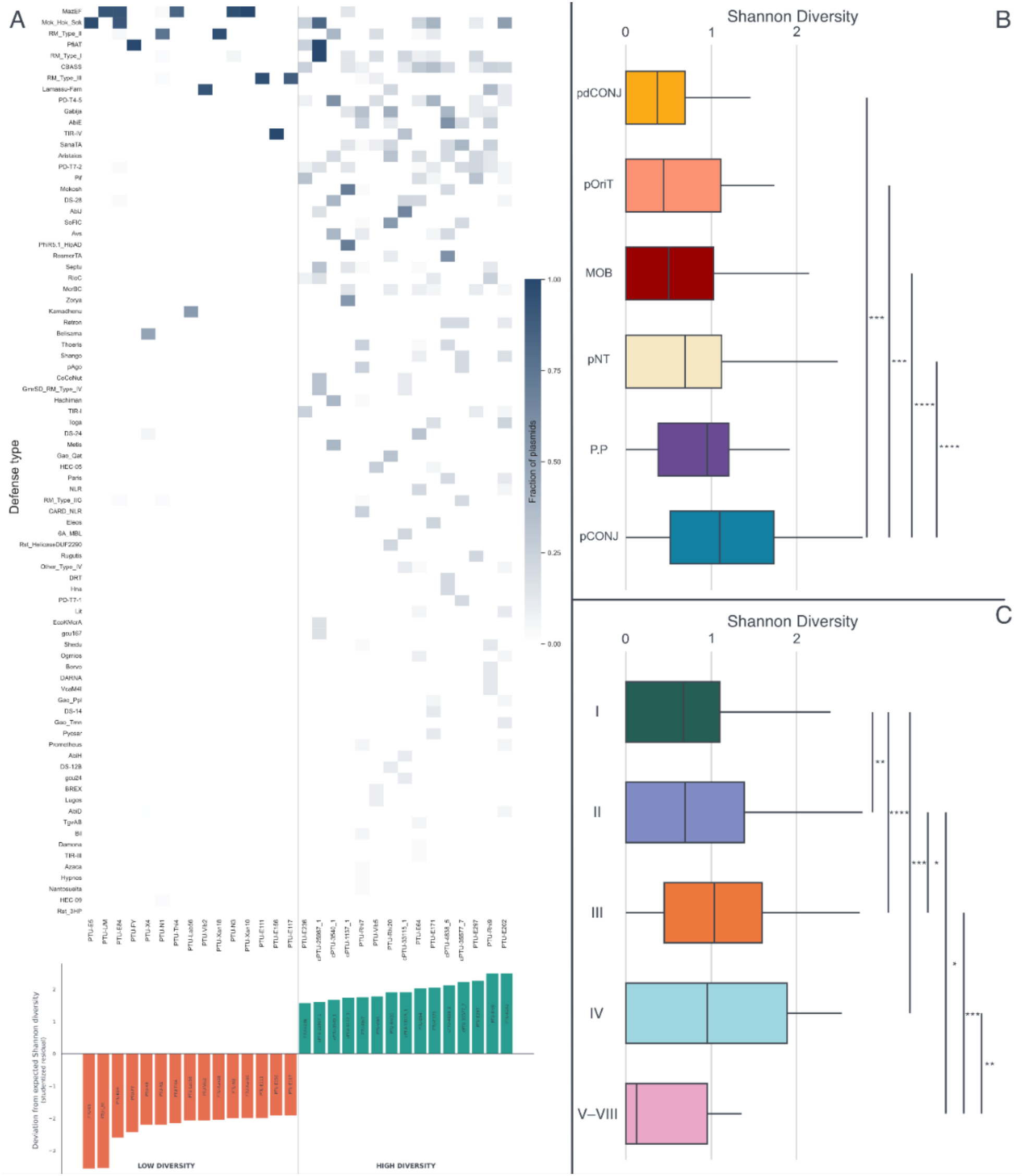
Diversity of defense systems within plasmid taxonomic units. **(A)** Deviation from expected Shannon entropy of defense systems. Bottom bars indicate the deviation from expected Shannon entropy given the number of defense systems in each PTU, as measured by studentized residuals. Negative (orange) and positive (green) residuals indicate lower and higher diversity than expected, respectively. For the heatmap, colors indicate the fraction of plasmids within each PTU encoding each defense type. **(B–C)** Distribution of alpha diversity (Shannon entropy) of defense systems within each PTU according to plasmid mobility **(B)** and host range **(C)**. The vertical line in each boxplot indicates the median, and the lower and upper hinges correspond to the first and third quartiles, respectively. Whiskers extend to 1.5 times the interquartile range from each hinge. Statistical significance was assessed using Mann–Whitney U tests (\**P* ≤ 0.05, \*\**P* ≤ 0.01, \*\*\**P* ≤ 0.001, \*\*\*\**P* ≤ 0.0001).

### Specific PTUs are enriched in both AMR genes and defense systems

We performed the same enrichment analysis for AMR genes as for defense systems. Of the 1,562 PTUs in our dataset, 132 were significantly enriched in AMR genes. Of these, nearly half (47%, 62/132) were also enriched in defense systems, which is three times the frequency observed among PTUs not enriched in AMR genes (15%, 214/1,430). The most abundant co-enriched PTUs in our dataset were PTU-Pse9, PTU-Pse13, PTU-E61, PTU-FK and PTU-E135 (Fig. 5A-B). We then explored whether co-enrichment was associated with specific mobility types, host ranges or plasmid sizes (Fig. 5C-E). Because some mobility and host-range categories contained no co-enriched PTUs, we used Firth’s logistic regression to test these associations. Co-enrichment was significantly associated with both mobility and host range (*P* = 6.8 × 10⁻⁵ and *P* = 5.9 × 10⁻⁴, respectively, Table S8). Almost all co-enriched PTUs were either non-transmissible (47%) or conjugative (45%) (Fig. 5C). The frequency of co-enrichment increased from grade I to grade V PTUs (from 1.9% to 11.1%), before decreasing in the broadest host-range categories (Fig. 5D). Co-enriched PTUs comprised much larger plasmids than other PTUs (median sizes of 126.2 kb and 39.8 kb, respectively, Mann–Whitney U test, *P* = 3.45 × 10⁻¹³) (Fig. 5E). While plasmids of co-enriched PTUs were much larger than those of PTUs exclusively enriched in AMR genes (126.2 kb vs. 36.4 kb, Mann–Whitney U test, FDR-adjusted *P* < 10⁻⁴), their sizes did not differ significantly from those of PTUs exclusively enriched in defense systems (115.6 kb, FDR-adjusted *P* = 0.474). This association remained significant after accounting for mobility and the number of plasmids per PTU (*P* = 6.0 × 10⁻⁶), as well as after accounting for host range and the number of plasmids per PTU (*P* = 1.4 × 10⁻⁹). The associations with mobility and host range were also significant when accounting for plasmid size and the number of plasmids per PTU (*P* = 0.027 and *P* = 6.2 × 10⁻⁴, respectively, Table S7). Altogether, these results show that co-enrichment in defense and AMR genes is associated with mobility, host range and plasmid size.

**Figure 5:**
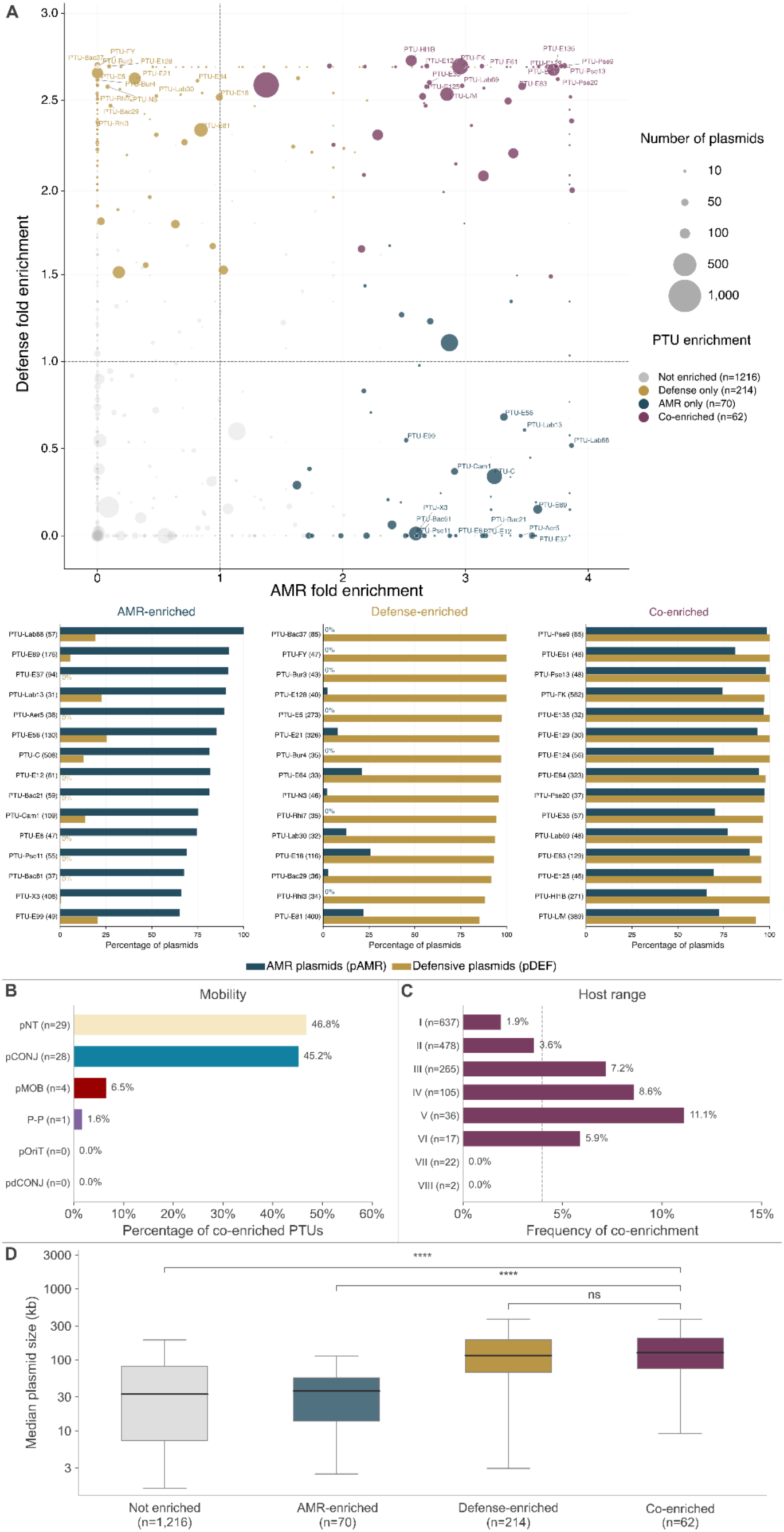
Specific PTUs are co-enriched in antimicrobial resistance genes and defense systems. **(A)** Fold enrichment of each PTU in plasmids encoding antimicrobial resistance genes and defense systems. Fold enrichment was calculated by comparing the frequency of pAMR or pDEF in each PTU with their respective frequencies in the remaining PTUs. Each circle represents a PTU and its size the number of plasmids in the PTU. PTUs enriched in pAMR only are shown in blue, PTUs enriched in pDEF only are shown in yellow, PTUs co-enriched are shown in purple. PTUs not enriched are shown in grey (Fisher’s exact test, FDR-adjusted *P* < 0.05). The bar plots below show the proportion of pAMR and pDEF in the top 15 PTUs of each enrichment category (containing at least 30 plasmids). **(B)** Distribution of mobility types among the 62 co-enriched PTUs. **(C)** Proportion of co-enriched PTUs according to host-range. The dashed line indicates the overall proportion of co-enriched PTUs. **(D)** Distribution of median plasmid sizes across PTUs according to their enrichment in pAMR and pDEF. Boxes delimit the interquartile range (IQR), horizontal lines indicate the median and whiskers extend to 1.5 times the IQR from each hinge (Mann–Whitney U test, ****FDR-adjusted *P* < 10⁻⁴, ns, not significant). In (B–D), numbers in parentheses indicate the number of PTUs in each category.

## Discussion

Plasmids are emerging as important actors of bacterial immunity^22–24,27^. Here, we test if defense systems are enriched in certain plasmid lineages and how this enrichment is associated with plasmid ecological traits. More than one third of the plasmids in our dataset, occurring in hosts from most bacterial phyla, encode defense systems. Despite this broad distribution, we found that plasmid lineages differ in the prevalence and diversity of the defense systems they carry. Some lineages lack defense systems entirely, whereas others consist almost exclusively of defensive plasmids, which may carry either the same type of defense system or a diverse repertoire of systems.

A recent study suggested an association between plasmid mobility and defense system carriage^22^. Here, we extend this finding by showing that both the prevalence and diversity of defense systems vary with two ecological traits of plasmids, their mobility and host range. We also reveal a striking association between plasmid size and defense carriage across mobility classes. Similar observations were recently reported in plasmids from ESKAPE pathogens^27^. In addition, larger plasmids tend to encode more defense systems, regardless of their mobility. This size dependence may partly explain the high prevalence of defense systems among conjugative plasmids, which are generally larger than mobilizable and non-transmissible plasmids. Yet, while conjugative plasmids carrying defenses are approximately twice as large as conjugative plasmids lacking defense, this difference reaches more than twenty-fold for mobilizable and non-transmissible plasmids, as well as for plasmids lacking a relaxase but carrying an origin of transfer. Large non-autonomous plasmids may originate from conjugative plasmids by the loss of genes involved in conjugation^28^. Some of these plasmids may thus have inherited their defense systems from their conjugative ancestors. This raises the question of whether larger plasmids are more likely to acquire defense systems or whether acquiring these systems favors the maintenance of larger plasmids. Indeed, some of the most frequent defense systems in our dataset, including toxin–antitoxin and restriction–modification systems, can stabilize plasmids through post-segregational killing^29–32^. The acquisition of such systems could facilitate the maintenance of otherwise costly plasmids in bacterial populations.

Phage-plasmids are also enriched in defense systems. This contrasts with previous observation that phage-plasmids are less frequently associated with antimicrobial resistance genes than conjugative and mobilizable plasmids^25^. Like other plasmids, phage-plasmids may benefit from limiting competition with other MGEs for host resources. Competition is expected to be stronger between organisms occupying similar ecological niches^33,34^. Since phage-plasmids transfer horizontally as viral particles, their ecological niche overlaps with other phages. Such competition may increase the selective pressure for the acquisition of anti-phage defense systems, which are also frequently encoded by other temperate phages^35,36^. Strong selection for these systems may come at the expense of other adaptive traits, such as antibiotic resistance, as the size of phage-plasmids DNA is constrained by the packaging capacity of their capsids^37^. In this respect, phage-plasmids may be more phages than plasmids.

We previously showed that plasmids carrying antimicrobial resistance genes tend to have broad host ranges^25^. Surprisingly, PTUs enriched in defense systems tend to have intermediate host ranges. The diversity of defense systems is also lower in PTUs with the broadest host ranges. Why PTUs with the broadest host ranges are less often enriched in defense? While some plasmids circulate among bacteria of different phyla, many phages infect only a subset of the strains of a single species^38^. Plasmids moving between distantly related bacteria are likely to encounter a large diversity of phages and therefore, one could expect that carrying defense systems would be advantageous. However, a defense system protecting one host may have no activity, or no benefit, in a different host genetic backgrounds^36^. This may reduce selection for defense system in plasmids with broad host ranges, unless they confer protection against a wide diversity of phages. It is also possible that, these plasmids encode defense systems with broad-spectrum activity, some of which may have yet to be identified.

Our analysis of the diversity of defense systems within PTUs suggests that similar levels of enrichment in defense systems may result from very different evolutionary processes. In some PTUs, most plasmids encode the same defense system, whereas in others we found a large diversity of defense genes. The former may result from an ancestral acquisition and its conservation in the lineage while the latter may reflect a rapid turnover of defense systems. In many PTUs enriched in defense systems but exhibiting low defense diversity, the only systems identified are Mok–Hok–Sok, MazEF or restriction–modification systems, all of which may contribute to plasmid maintenance through post-segregational killing^29–31^. Their conservation in plasmid lineages may therefore be favored even in the absence of phage predation. In other PTUs, the only defense systems identified are Belisama, Kamadhenu or TIR-IV, for which the reported mechanisms are consistent with abortive infection^11,24,39^ . Their conservation within a plasmid lineage may be explained in at least two ways, which are not mutually exclusive: the system may be particularly effective against phages infecting the usual hosts of these plasmids, and/or implicated in other functions yet to be identified, such as plasmid maintenance. If so, we may overestimate the fraction of plasmids conferring protection against phages. In contrast, we found a large diversity of defense systems in some PTUs composed of very few plasmids. For example, PTU-E202 (17 plasmids) and PTU-Rhi9 (8 plasmids) encode respectively 21 and 13 different types of defense systems. Given the small number of plasmids sampled in these PTUs, their defense diversity is likely to be much greater. The analysis of their accessory genomes may thus lead to the identification of novel defense systems.

We also investigated if the same plasmid lineages could be enriched in both antimicrobial resistance genes and defense systems. PTUs enriched in antimicrobial resistance genes are three times as frequently enriched in defense systems as the other PTUs. These results suggest that many plasmid lineages involved in AMR dissemination may also contribute to the spread of defense systems. Consistent with the association of both traits with conjugative plasmids, nearly half of the co-enriched PTUs are predominantly composed of conjugative plasmids. Surprisingly, we found that non-transmissible plasmids are equally represented among the co-enriched PTUs. This may have at least two explanations. Some of these non-transmissible plasmids may have inherited both traits from conjugative ancestors that lost or inactivated conjugation genes^40^. Alternatively, they may encode conjugation systems that were not detected by our methods. For example, plasmids in PTU-Pse9 and PTU-Pse13 encode components of type IV secretion system previously shown to be involved in the conjugative transfer^41,42^. Therefore, we may underestimate the contribution of conjugative plasmids to the joint dissemination of antimicrobial resistance genes and defense systems.

Why are some plasmid lineages so frequently associated with both traits? Plasmids carrying antimicrobial resistance genes are among those with the fastest turnover of gene repertoires^25^. If their genomic plasticity facilitates the acquisition of antimicrobial resistance genes, it may likewise favor the acquisition of other adaptive traits, including defense systems. Plasmids in co-enriched PTUs were more than three times larger than plasmids in AMR-enriched PTUs and similar in size to those in defense-enriched PTUs. This resemblance raises the possibility that some of the co-enriched PTUs acquired AMR genes after becoming enriched in defense systems. As suggested above, some defense systems may also act as addiction systems that favor the maintenance of costly plasmids and therefore contribute to the persistence of other accessory genes, including those conferring resistance to antibiotics. If so, the acquisition of defense systems may have contributed to the emergence of plasmid involved in the spread of antimicrobial resistance. When encoded on the same plasmid, defense systems and antimicrobial resistance genes may be co-maintained through selection for either trait. The epidemiology of these plasmid lineages may therefore deserve particular attention as interest in phage therapy increases as an alternative or complement to antibiotic treatments.

Overall, our results suggest that a subset of plasmid lineages play a key role in the dissemination of bacterial immunity. The acquisition of these plasmids may allow bacteria to rapidly adapt to fluctuating selective pressures imposed by parasitic MGEs. Furthermore, the advantages conferred by defense systems may favor the persistence and spread of the plasmids encoding them. It remains to be determined how the costs and benefits of carrying these systems vary with the abundance and diversity of competing MGEs.

## Materials and Methods

### Plasmid Dataset

The dataset used in this study consists of all plasmids from the NCBI RefSeq database of high-quality complete nonredundant bacterial genomes (https://ftp.ncbi.nlm.nih.gov/genomes/refseq/, last accessed in August 2025). These genomes contain 62,255 plasmids. To avoid the misidentification of secondary chromosomes as plasmids, plasmids larger than 500 kb were excluded^43,44^. The complete list of the 60,674 plasmids analyzed in this study can be found in Supplementary Table S1.

### Coding Sequence Prediction

To ensure that sequence annotation was homogeneous and appropriate for our purposes, all plasmid sequences were reannotated using Prodigal v2.6.3^45^ with the “-p meta” option to identify putative protein-coding genes.

### Plasmid Mobility Prediction

Conjugative systems were detected using MacSyFinder *v2.07rc*^46^ with the “Plasmids” models of the CONJScan module. Briefly, MacSyFinder uses HMM protein profiles and a set of rules, defined in the models, describing the presence and proximity of the different components of a system. MacSyFinder was used with default parameters and all CONJScan models were run simultaneously.

Plasmids were then classified according to the conjugation genes they encode^40^. Plasmids encoding a complete mating pair formation (MPF) system and a relaxase were classified as conjugative (pCONJ). The remaining plasmids encoding a relaxase were classified as mobilizable (pMOB). Plasmids lacking a relaxase but carrying an origin of transfer (oriT) were classified as pOriT. These plasmids may be mobilized by a relaxase and an MPF system encoded in *trans*. Origins of transfer were identified using BLASTN (*v2.09.0+*)^47^ with the parameters “-task blastn-short -evalue 0.01”, retaining hits with more than 80% identity and 80% coverage, and a dataset of 91 origins of transfer^28^.

Phage-plasmids (P-P) were identified using tyPPing with default parameters^48^. The remaining plasmids were considered putatively non-transmissible (pNT).

### Detection of Defense Systems and Antimicrobial Resistance Genes

Plasmid protein sequences were screened for defense systems using DefenseFinder v3.0.0^26^ with default parameters and the database of models downloaded in May 2026. Only systems predicted to be complete were retained. Plasmids encoding at least one defense system were classified as defensive plasmids (pDEF). Throughout the text, defense system types and subtypes correspond to those defined by DefenseFinder.

Antimicrobial resistance genes were identified using AMRFinderPlus v4.0.2^49^ with default parameters and the database version of May 2025. Plasmids encoding at least one antimicrobial resistance gene were classified as pAMR.

### Plasmid Taxonomy and Host-Range Predictions

Plasmids were assigned to plasmid taxonomic units (PTUs) using COPLA v1 with default parameters^13^ and with the PTU database of January 2026. Plasmids in our dataset were assigned to 1,562 PTUs. We used these plasmids for analyses performed at the level of PTUs (Supplementary Table S2).

The host range of a PTU reflects the taxonomic diversity of the bacterial hosts in which its plasmids have been found^16^. PTUs were classified according to their host range, with increasing grades corresponding to broader host ranges. Plasmids of Grade I PTUs are found in strains of the same species, those of Grade II in different species of the same genus, those of Grade III in different genera of the same family and those of Grade IV in different families of the same order. Grades V to VIII correspond to PTUs found in bacteria belonging to different orders or higher taxonomic ranks. These last four grades were grouped in analyses of defense enrichment and diversity because of the small number of PTUs in each category.

The mobility of a PTU was defined as the most frequent mobility type among its plasmids^25^. The size of plasmids within a PTU was given by their median size and the abundance of a PTU by the number of plasmids assigned to it.

### Enrichment of Plasmid Taxonomic Units in pDEF and pAMR

To identify PTUs enriched in pDEF, we compared the frequency of pDEF within each PTU with that in all other PTUs using one-sided Fisher’s exact tests. The resulting *P*-values were corrected for multiple testing using Benjamini–Hochberg. PTUs with an adjusted *P*-value below 0.05 were considered enriched in pDEF. The same analysis was performed independently for pAMR.

Fold enrichment was calculated as the ratio of the frequency of pDEF or pAMR within each PTU to their respective frequencies among plasmids of all other PTUs. PTUs significantly enriched in both pDEF and pAMR were considered co-enriched.

### Statistical Analyses

All statistical analyses were performed in Python 3.9 using SciPy and “statsmodels”. To test difference between groups, we used two-sided Mann–Whitney U tests. We tested correlation using correlations Spearman’s rank correlation. When needed, P-values were corrected for multiple testing using the Benjamini–Hochberg. All logistic regressions were logistic regressions. Because some categories contained no co-enriched PTUs, the analyses of co-enrichment in pDEF and pAMR, were performed using Firth’s penalized logistic regression (Firth 1993). Host-range from V to VIII were grouped due to the small number of PTUs in each grade. The diversity of defense systems was estimated using Shannon entropy. We used studentized residuals to identify PTUs with lower (< −1) or higher (> 1) diversity than expected.

## Acknowledgements

This work was supported by the ATIP-Avenir program, the Fondation pour la Recherche Médicale (grant number FSER202502020962) to A.C and by the French junior professor chair ANR grant to C.C. (ANR-23-CPJ1-0053-01).

## Author contributions

A.C. and C.C. conceived the project. A.J. and C.C. conducted bioinformatic and statistical analyses. A.C. and C.C. analyzed the data. All authors interpreted data. A.C. and C.C. wrote the paper, with contributions from R.C. Supervision and funding acquisition: C.C. and A.C.

## Competing interests

The authors declare no competing interests.

## Notes

### Competing Interest Statement

The authors have declared no competing interest.

## References

1. Georjon, H. & Bernheim, A. The highly diverse antiphage defence systems of bacteria. Nat. Rev. Microbiol. 21, 686–700 (2023).

2. Beamud, B., Benz, F. & Bikard, D. Going viral: The role of mobile genetic elements in bacterial immunity. Cell Host Microbe 32, 804–819 (2024).

3. Vassallo, C. N., Doering, C. R., Littlehale, M. L., Teodoro, G. I. C. & Laub, M. T. A functional selection reveals previously undetected anti-phage defence systems in the E. coli pangenome. Nat. Microbiol. 7, 1568–1579 (2022).

4. Rocha, E. P. C. & Bikard, D. Microbial defenses against mobile genetic elements and viruses: Who defends whom from what? PLOS Biol. 20, e3001514 (2022).

5. Hochhauser, D., Millman, A. & Sorek, R. The defense island repertoire of the Escherichia coli pan-genome. PLoS Genet. 19, e1010694 (2023).

6. Fillol-Salom, A. et al. Bacteriophages benefit from mobilizing pathogenicity islands encoding immune systems against competitors. Cell 185, 3248–3262.e20 (2022).

7. Rousset, F. et al. Phages and their satellites encode hotspots of antiviral systems. Cell Host Microbe 30, 740–753.e5 (2022).

8. Hussain, F. A. et al. Rapid evolutionary turnover of mobile genetic elements drives bacterial resistance to phages. Science 374, 488–492 (2021).

9. LeGault, K. N. et al. Temporal Shifts in Antibiotic Resistance Elements Govern Virus-Pathogen Conflicts. *bioRxiv* 2020.12.16.423150 (2020) doi:10.1101/2020.12.16.423150.

10. Botelho, J. Defense systems are pervasive across chromosomally integrated mobile genetic elements and are inversely correlated to virulence and antimicrobial resistance. Nucleic Acids Res. 51, 4385–4397 (2023).

11. Darracq, B. et al. Sedentary chromosomal integrons as biobanks of bacterial antiphage defense systems. Science 388, eads0768 (2025).

12. Kieffer, N. et al. Mobile integrons encode phage defense systems. Science 388, eads0915 (2025).

13. Redondo-Salvo, S. et al. COPLA, a taxonomic classifier of plasmids. BMC Bioinformatics 22, 390 (2021).

14. Cury, J., Abby, S. S., Doppelt-Azeroual, O., Néron, B. & Rocha, E. P. C. Identifying Conjugative Plasmids and Integrative Conjugative Elements with CONJscan. in Horizontal Gene Transfer (ed. De La Cruz, F.) vol. 2075 265–283 (Springer US, New York, NY, 2020).

15. Teunis, G., Roer, L., Schürch, A. C., Mughini-Gras, L. & Hendrickx, A. P. A. Plasmid typing challenges in the era of genomic antimicrobial resistance surveillance. Trends Microbiol. 10.1016/j.tim.2026.09.002 (2026) doi:10.1016/j.tim.2026.09.002.

16. Redondo-Salvo, S. et al. Pathways for horizontal gene transfer in bacteria revealed by a global map of their plasmids. Nat. Commun. 11, 3602 (2020).

17. Castañeda-Barba, S., Top, E. M. & Stalder, T. Plasmids, a molecular cornerstone of antimicrobial resistance in the One Health era. Nat. Rev. Microbiol. 22, 18–32 (2024).

18. Cram, D., Ray, A. & Skurray, R. Molecular analysis of F plasmid pif region specifying abortive infection of T7 phage. Mol. Gen. Genet. MGG 197, 137–142 (1984).

19. Pecota, D. C. & Wood, T. K. Exclusion of T4 phage by the hok/sok killer locus from plasmid R1. J. Bacteriol. 178, 2044–2050 (1996).

20. Hill, C., Miller, L. A. & Klaenhammer, T. R. Nucleotide sequence and distribution of the pTR2030 resistance determinant (hsp) which aborts bacteriophage infection in lactococci. Appl. Environ. Microbiol. 56, 2255–2258 (1990).

21. O’Connor, L., Coffey, A., Daly, C. & Fitzgerald, G. F. AbiG, a genotypically novel abortive infection mechanism encoded by plasmid pCI750 of Lactococcus lactis subsp. cremoris UC653. Appl. Environ. Microbiol. 62, 3075–3082 (1996).

22. Zheng, H. et al. Plasmids as persistent genetic reservoirs of bacterial defense systems in wastewater treatment. Microbiome 14, 50 (2026).

23. Ślesak, W., Jedryszek, P., Cazares, D., Matlock, W. & MacLean, R. C. Plasmids link antibiotic resistance genes and phage defense systems in E. coli. 2025.07.25.666796 Preprint at 10.1101/2025.07.25.666796 (2025).

24. Grafakou, A. et al. Discovery of antiphage systems in the lactococcal plasmidome. Nucleic Acids Res. 52, 9760–9776 (2024).

25. Coluzzi, C. & Rocha, E. P. C. The Spread of Antibiotic Resistance Is Driven by Plasmids Among the Fastest Evolving and of Broadest Host Range. Mol. Biol. Evol. 42, msaf060 (2025).

26. Tesson, F. et al. Systematic and quantitative view of the antiviral arsenal of prokaryotes. Nat. Commun. 13, 2561 (2022).

27. Farooq, A. et al. Interactions of antiphage defense systems in the ESKAPE pathogen plasmids. Mob. DNA 17, 31 (2026).

28. Ares-Arroyo, M., Coluzzi, C. & Rocha, E. P. C. Origins of transfer establish networks of functional dependencies for plasmid transfer by conjugation. Nucleic Acids Res. 51, 3001–3016 (2023).

29. Mendoza-Guido, B. & Rojas-Jimenez, K. Beyond plasmid addiction: the role of toxin–antitoxin systems in the selfish behavior of mobile genetic elements. J. Bacteriol. 207, e00232–25 (2025).

30. Kulakauskas, S., Lubys, A. & Ehrlich, S. D. DNA restriction-modification systems mediate plasmid maintenance. J. Bacteriol. 177, 3451–3454 (1995).

31. Kozlova, S., Morozova, N., Ispolatov, Y. & Severinov, K. Dependence of post-segregational killing mediated by Type II restriction-modification systems on the lifetime of restriction endonuclease effective activity. mBio 15, e0140824 (2024).

32. Fraikin, N. & Van Melderen, L. Single-cell evidence for plasmid addiction mediated by toxin– antitoxin systems. Nucleic Acids Res. 52, 1847–1859 (2024).

33. Chesson, P. Mechanisms of Maintenance of Species Diversity. Annu. Rev. Ecol. Syst. 31, 343–366 (2000).

34. Pianka, E. R. Niche Overlap and Diffuse Competition. Proc. Natl. Acad. Sci. 71, 2141–2145 (1974).

35. Patel, P. H. & Maxwell, K. L. Prophages provide a rich source of antiphage defense systems. Curr. Opin. Microbiol. 73, 102321 (2023).

36. Brenes, L. R. & Laub, M. T. E. coli prophages encode an arsenal of defense systems to protect against temperate phages. Cell Host Microbe 33, 1004–1018.e5 (2025).

37. Pfeifer, E., Moura de Sousa, J. A., Touchon, M. & Rocha, E. P. C. Bacteria have numerous distinctive groups of phage–plasmids with conserved phage and variable plasmid gene repertoires. Nucleic Acids Res. 49, 2655–2673 (2021).

38. Holtappels, D., Alfenas-Zerbini, P. & Koskella, B. Drivers and consequences of bacteriophage host range. FEMS Microbiol. Rev. 47, fuad038 (2023).

39. Wang, S. et al. The role of TIR domain-containing proteins in bacterial defense against phages. Nat. Commun. 15, 7384 (2024).

40. Coluzzi, C., Garcillán-Barcia, M. P., de la Cruz, F. & Rocha, E. P. C. Evolution of Plasmid Mobility: Origin and Fate of Conjugative and Nonconjugative Plasmids. Mol. Biol. Evol. 39, msac115 (2022).

41. Feng, Z., Wang, L., Guan, Q., Chu, X. & Luo, Z.-Q. *Acinetobacter baumannii* coordinates central metabolism, plasmid dissemination, and virulence by sensing nutrient availability. mBio 14, e02276–23 (2023).

42. Cazares, A. et al. A megaplasmid family driving dissemination of multidrug resistance in Pseudomonas. Nat. Commun. 11, 1370 (2020).

43. Smillie, C., Garcillán-Barcia, M. P., Francia, M. V., Rocha, E. P. C. & De La Cruz, F. Mobility of Plasmids. Microbiol. Mol. Biol. Rev. 74, 434–452 (2010).

44. Harrison, P. W., Lower, R. P. J., Kim, N. K. D. & Young, J. P. W. Introducing the bacterial ‘chromid’: not a chromosome, not a plasmid. Trends Microbiol. 18, 141–148 (2010).

45. Hyatt, D. et al. Prodigal: prokaryotic gene recognition and translation initiation site identification. BMC Bioinformatics 11, 119 (2010).

46. Néron, B. et al. MacSyFinder v2: Improved modelling and search engine to identify molecular systems in genomes. Peer Community J. 3, (2023).

47. Camacho, C. et al. BLAST+: architecture and applications. BMC Bioinformatics 10, 421 (2009).

48. Ilchenko, K., Bonnin, R. A., Rocha, E. P. C. & Pfeifer, E. Efficient detection and typing of phage-plasmids. mBio 17, e03000–25 (2026).

49. Feldgarden, M. et al. AMRFinderPlus and the Reference Gene Catalog facilitate examination of the genomic links among antimicrobial resistance, stress response, and virulence. Sci. Rep. 11, 12728 (2021).

