## Supplementary material for "The distribution and diversity of plasmid-encoded defense systems vary with plasmid taxonomy and ecology": Supp_figures

*Correspondence to: charles.coluzzi@univ-lyon1.fr; anne.chevallereau@cnrs.fr


### Supplementary information

#### Table of contents


*Tables:*

Table S1: Plasmids used in the study.

Table S2: Plasmid taxonomic units in our dataset.

Table S3: Logistic regression analysis of the association between plasmid mobility and enrichment in pDEF.

Table S4: Logistic regression analysis of the association between plasmid mobility and enrichment in pDEF accounting for plasmid size and PTU abundance.

Table S5: Logistic regression analyses of the association between plasmid host range and enrichment in pDEF.

Table S6: Diversity of defense systems within PTUs enriched in pDEF.

Table S7: Logistic regression analyses of the associations between defense system diversity, plasmid mobility and host range.

Table S8: Firth’s logistic regression analyses of the associations between co-enrichment in pDEF and pAMR, plasmid mobility, host range and size.

*Figures:*

Figure S1: Number of defense systems encoded by pDEF according to their mobility.

Figure S2: Size distributions of plasmids encoding and lacking defense systems.

Figure S3: Number of distinct defense system types per PTU.

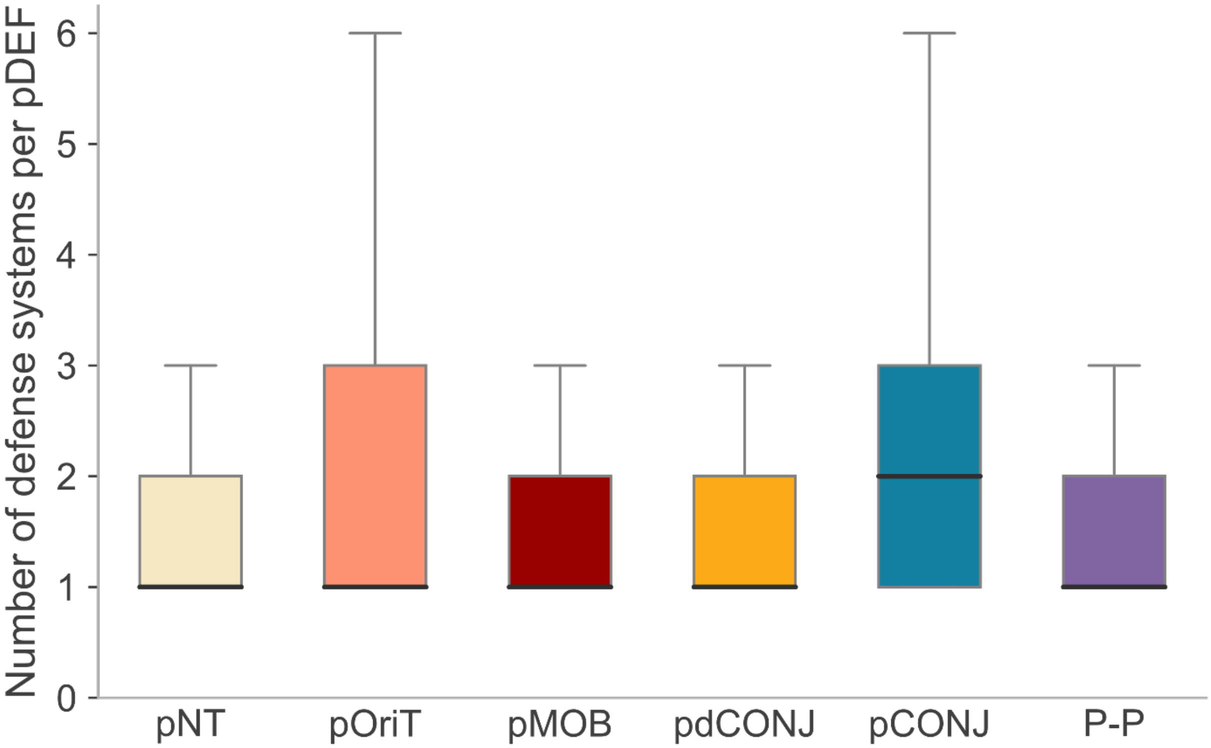


**Figure S1: Number of defense systems encoded by pDEF according to their mobility.**
Only plasmids encoding at least one defense system (pDEF) were included. Boxes delimit the interquartile range (IQR), horizontal lines indicate the median and whiskers extend to the most extreme observations within 1.5 times the IQR from each hinge.

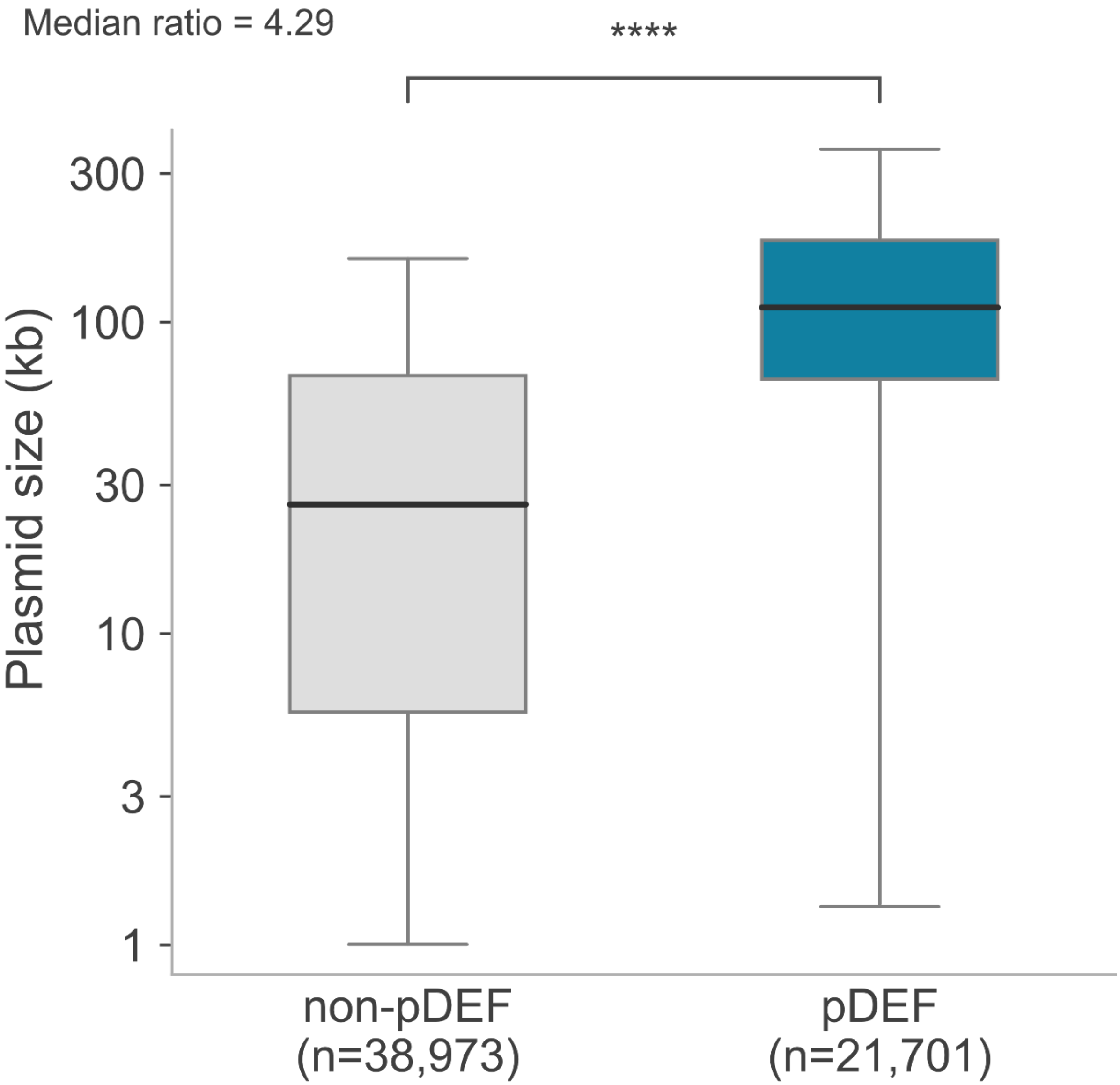


**Figure S2: Size distributions of plasmids encoding and lacking defense systems.**
pDEF are in blue and non-pDEF are in grey. Plasmid sizes are shown on a logarithmic scale. The ratio of the median sizes of pDEF and non-pDEF is indicated top right. Boxes delimit the interquartile range (IQR), horizontal lines indicate the median and whiskers extend within 1.5 times the IQR from each hinge (two-sided Mann–Whitney U test, ****$P < 10^{-4}$).

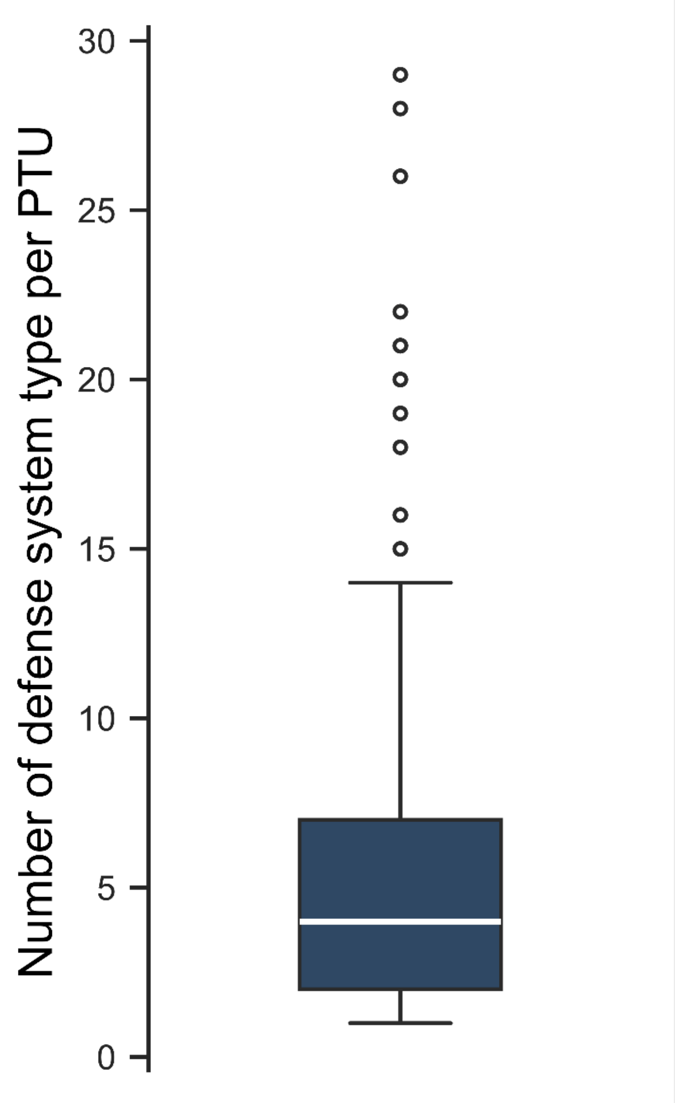


**Figure S3: Number of distinct defense system types per PTU.**
Distribution of the number of distinct defense system types identified in each of the 276 PTUs enriched in pDEF. The box delimits the interquartile range (IQR), the white horizontal line indicates the median and whiskers extend to the most extreme observations within 1.5 times the IQR from each hinge. Open circles indicate outliers.
